# A comprehensive, interaction-level benchmark of nine docking methods for RNA-small molecule complexes: binding affinity, pose prediction, and virtual screening

**DOI:** 10.64898/2026.12.11.773432

**Authors:** Suraj Ugrani, Matthew Holcomb, Allison Barkdull, Diogo Santos-Martins, Stefano Forli, Megan Ken

**Author notes:** Correspondence: Megan Ken,; Stefano Forli. Authors contributed equally (Matthew Holcomb, Allison Barkdull).

## Abstract

Structure-based computational docking is widely used for small-molecule drug discovery, but its reliability for RNA targets remains poorly characterized compared to protein targets. Here we present, to our knowledge, the most comprehensive benchmark to date of established docking engines and their native scoring functions on RNA targets, evaluating nine docking-scoring methods (AutoDock6, AutoDock4, Vina, rDock, rDock-solv, Dock6, ICM, Glide, and Glide-NA) across all three major axes of docking performance: (1) correlation between docking score and experimental binding free energy, using a curated PDBbind-derived set of RNA-ligand complexes with verified affinities; (2) pose-prediction accuracy, measured RMSD to crystallographic poses across over 300 complexes curated from the <u>HA</u>rnessing <u>RIBO</u>nucleic acid—<u>S</u>mall molecule <u>S</u>tructures (HARIBOSS) dataset; and (3) virtual screening power, assessed by ROC-AUC and BEDROC against a 651-compound library docked to multiple HIV-1 trans-activation response element RNA (TAR) receptor conformations and against three additional RNA targets from the <u>R</u>epository <u>O</u>f <u>BI</u>nders to <u>N</u>ucleic acids (ROBIN) library. We characterize the interaction types (hydrogen bonds, cation–π/anion contacts, π-stacking, Mg²⁺-mediated contacts) that docking programs reproduce or miss, offering a mechanistic explanation for why current scoring functions succeed or fail for RNA. Our results identify program-specific strengths across these metrics and a consistent group of top-performing methods across all three benchmark axes (ICM, Glide-NA, Glide, AutoDock6, and Vina). We also show that across programs the van der Waals term alone recovers most of the affinity and screening signal, evidence that failure of RNA docking arises from scoring rather than sampling, and that electrostatics is the component most in need of reparameterization to improve performance for RNA.

## Introduction

Over the past three decades, RNA has become established as a target class for small-molecule drug development. Like proteins, RNA molecules fold into defined three-dimensional architectures, and the loops, bulges and junctions of those folds create pockets that small molecules can occupy [1,2]. Ligands bound to structured RNA elements can alter RNA structure and associated functions, including redirecting splicing, blocking translation initiation, triggering degradation, or disrupt assembly of RNA–protein complexes [3,4]. The most successful case to date is risdiplam, approved in 2020 for spinal muscular atrophy, which acts by binding SMN2 pre-mRNA and promoting exon 7 inclusion [5,6]. Expanding efforts to target RNA are motivated by the potential of unlocking previously “undruggable” spaces. Roughly 75% of the human genome is transcribed, whereas only about 1.5% is translated [7], so the transcriptome presents regulatory elements with no protein counterpart, including those encoding proteins that lack the well-defined pockets small molecules require. Additionally, many clinically important pathogens store and regulate their genetic information in RNA [8]. The limiting factor is no longer target availability but selectivity. RNA offers a narrower chemical alphabet and greater conformational plasticity than a protein pocket, and we lack the large scale of structural data on RNA-ligand complexes that are available for proteins [9]. Methods that predict where and how a small molecule engages an RNA fold are therefore central to the field’s progress.

Molecular docking is the workhorse of structure-based ligand discovery [10]. It is used primarily for virtual screening of small-molecule libraries, with the goal of identifying binders of a specific protein or nucleic acid implicated in disease. A docking program performs two distinct predictions: it predicts the bound conformation, or “pose”, of a ligand, and it assigns that pose a score intended to estimate binding affinity. Success therefore requires both that the true pose be sampled during the conformational search and that the scoring function rank it as the most favorable one. Most widely used scoring functions combine the same physical interaction terms, van der Waals (vdW) and electrostatic contributions, hydrogen bonding, desolvation, hydrophobic burial and torsional entropy penalties, with relative weights fitted empirically to experimental data. Critically, the training sets used for this calibration are, for almost all programs, dominated by protein–ligand complexes. AutoDock4 [11], Vina [12], Dock6 [13], Glide [14] and ICM [15] were all developed and parametrized in this way. A smaller number of methods target nucleic acids explicitly: rDock was designed for both proteins and nucleic acids [16], and Glide-NA adapts an established protein scoring function to nucleic acids [17].

This protein-centric development is likely responsible for the poor performance that protein docking programs often show on RNA, in both pose prediction and scoring [18–20]. RNA presents a different recognition problem. Its highly anionic backbone and the general absence of deep, hydrophobic pockets mean that ligand recognition is dominated by electrostatics, stacking and hydrogen bonding rather than by hydrophobic burial [1,3,21], so scoring functions calibrated on protein–ligand interactions are unlikely to be optimal. Interactions mediated by water molecules and by divalent ions are also far more common at RNA surfaces, yet most programs are not parametrized to treat explicit solvent or ions [22,23]. Finally, RNA is conformationally flexible and frequently lacks a preformed binding pocket, complicating both receptor preparation and the conformational search [24,25].

Systematic assessment of docking against RNA is roughly two decades old. Detering and Varani provided the first validation of protein-derived docking tools on RNA–small-molecule complexes, reporting that native poses were reproduced to within 2.5 Å in 50–60% of cases and that the cognate ligand ranked within the top 10% of a screening database for more than half of their targets [26]. Those figures were encouraging but obtained on a small and chemically narrow test set; evaluations on larger, more diverse benchmarks have been considerably less optimistic. Two complementary large-scale studies appeared in 2023. Jiang *et al.* assembled what was then the largest structure-based nucleic-acid–ligand data set (800 non-covalent complexes) and evaluated eight programs, six developed for proteins (LeDock, Surflex-Dock, DOCK6, AutoDock, AutoDock Vina, PLANTS) and two intended for nucleic acids (rDock, RLDOCK), on both binding-pose and binding-affinity prediction [27]. Agarwal *et al.* independently tested AutoDock4, Vina and rDock on 173 RNA–small-molecule crystal structures and separated two regimes: a reference-ligand setting, in which a known bound ligand defines the search space, and the blind setting representative of early-stage discovery. Performance degraded sharply in the latter, to success rates near 27% for both Vina and rDock [28]. Gunasinghe *et al.* subsequently compared Vina, HADDOCK and HDOCK against the RNA-specific RLDOCK across cognate docking, blind docking, scoring and ranking, and found that only RLDOCK exceeded a 70% success rate for the top-scoring pose in the cognate case [18].

A consistent pattern runs through these studies: near-native poses are generated far more often than they are ranked first. Jiang *et al.* report top-ranked success rates of 27–36% for their three best-performing programs, rising to 64–76% when the closest pose anywhere in the generated ensemble is counted [27]. Agarwal *et al.* observe the same gap on a stricter definition, between the top-scored pose and the best of the top five [28]. The limiting step is therefore discrimination rather than search: near-native geometries are being sampled and then discarded, the signature expected if the scoring function, and not the sampling engine, is the component that was never parametrized for this class of target. That diagnosis, however, rests almost entirely on a single axis of performance. Pose prediction is by far the most frequently assessed property in RNA docking benchmarks whereas screening power, the ability to enrich known true binders over decoys, is reported in comparatively few studies, and agreement between docking scores and measured affinities in fewer still. These three metrics report on very different aspects of performance and are not interchangeable. A program may place a ligand accurately yet rank chemically distinct ligands poorly against one another, and enrichment in a prospective screen depends on how a scoring function behaves across a diverse library rather than on how it ranks alternative poses of one ligand. For a practitioner selecting a method for a prospective campaign, screening benchmarks are therefore the more informative test, even though pose-prediction benchmarks are the more numerous. Equally, the physical features invoked to explain poor RNA performance such as the dominance of electrostatics and stacking, the prevalence of water- and ion-mediated contacts, and the absence of a preformed pocket, are generally offered as post hoc rationalizations rather than tested as variables, so it remains unclear which of them a scoring function would have to address to improve.

Here we mechanistically evaluate nine docking and scoring methods along the three major benchmarks for docking performance: correlation of docking scores with experimentally determined binding free energies, pose-prediction accuracy, and virtual screening power. To decouple scoring from pose prediction in the first of these, we score experimentally determined ligand poses directly, both as deposited and after a local ligand minimization under each program’s own scoring function, which relieves steric clashes introduced during structure preparation while keeping the ligand close to its crystallographic position. We also ask how cofactors modulate score–affinity agreement, focusing on crystallographic waters and divalent cations, which are known to stabilize RNA structure. To connect these performance differences to the underlying recognition chemistry, we compute structural interaction fingerprints for each scored pose and ask which contact types (such as hydrogen bonds, cation–π/anion contacts, π-stacking, and Mg²⁺-mediated contacts) distinguish the cases each method scores well from those it does not. Redocking, however, assumes a receptor conformation that is unknown in a prospective campaign, so we complement it with a virtual screening benchmark against multiple HIV-1 TAR conformations using a library of established hits and non-hits [24] and against three additional RNA targets from the ROBIN library [29] (a thiamine pyrophosphate riboswitch, telomeric repeat-containing RNA, and the expression and nuclear retention element). Together these studies both characterize how some of the mostly widely used docking methods perform on RNA and resolve that performance into its contributing parts.

## Results

### Assessment of how well docking programs predict experimental binding energies

An important measure of docking performance is how well docking scores predict experimentally measured binding energies. To assess this, we curated a dataset of RNA-small molecule ligand complexes with atomic resolution structural models as well as corresponding binding energies. This set was curated by taking a subset of the PDBbind dataset [30] with experimentally determined X-ray structures and K_d_ values.

We studied the extent of correlation between docking scores and experimental binding affinities by calculating Pearson’s R (R_p_) and Spearman’s ρ (ρ_s_) between the two quantities for Set 1. Correlations were calculated using scores for the crystal pose and poses predicted by docking given the crystal pose (called ‘crystal-docked’) and a ligand conformer computationally generated from SMILES (called ‘random-docked’) as input. To test the effect of water and ions on scoring, the analysis for the crystal pose was repeated for two subsets: (i) the ‘water’ subset containing only structures with at least 1 water molecule and no ions within 5 Å of the ligand and (ii) the ‘ion’ subset containing only structures with at least 1 ion within 5 Å of the ligand. To test the contribution of the vdW term, the crystal pose correlation analysis was also done using only the vdW or steric term of each method instead of its total score.

For the full set, using the total score determined by each scoring function, we found that Glide-NA with dry receptors has the highest R_p_ and ρ_s_ (0.55 and 0.57), while Dock6 and ICM, both with wet receptors, have the lowest R_p_ (0.26) and ρ_s_ (0.21) values, respectively (Fig. 1a). Despite this, Dock6 has a higher ρ_s_ than both rDock methods. Most methods show slightly lower correlations with wet receptors compared to with dry. This difference is largest for rDock-solv (ΔR_p_ = 0.06 and Δρ_s_ = 0.09) and AutoDock4 (ΔR_p_ = 0.06 and Δρ_s_ = 0.08). Most methods score the wet receptors more favorably (Fig.SI)

**Figure 1.**
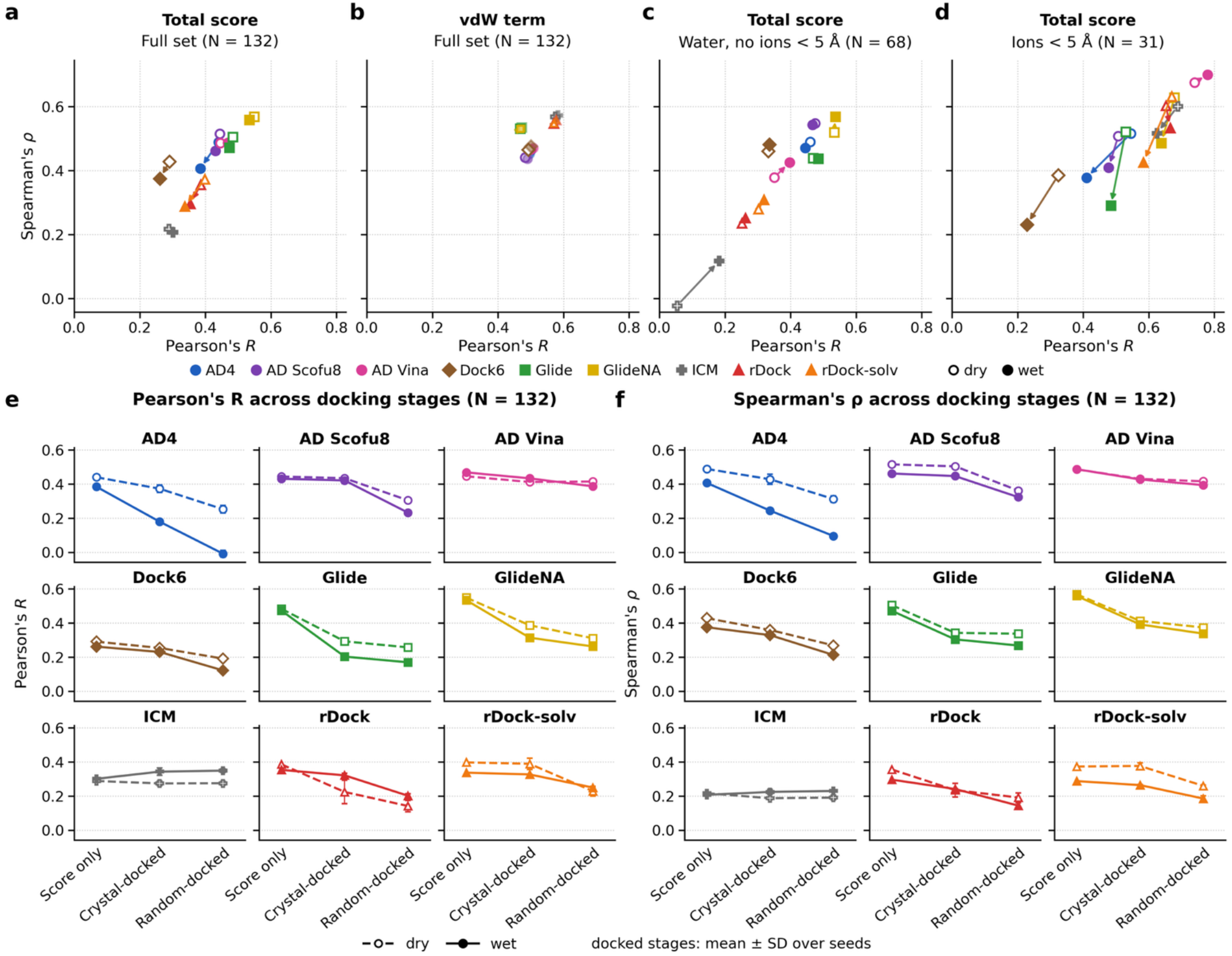
Scoring performance on Set 1 and influence of water, ions, and ligand input pose. Pearson’s R (R_p_) and Spearman’s ρ (ρ_s_) between docking scores and experimental ΔG for nine methods with dry and wet receptors. a-d, Correlations for crystal pose using total score (a) and vdW term only (b) for the full Set 1; and using total score for the subset with waters but no ions within 5 Å of the ligand (c) and the subset with ions within 5 Å of the ligand (d). (e), R_p_ and (f), ρ_s_ for total score of the crystal pose and of the poses predicted starting from the crystal pose and a pose generated from SMILES (notated as “random”). R_p_ and ρ_S_ for the predicted poses are the mean across 3 repeats for all methods except Glide and Glide-NA.

When looking at the full set, but scoring using only the vdW term for each scoring function, we find that overall correlation values are typically higher than or comparable to the total score correlations (Fig. 1b). The vdW correlations are insensitive to the presence of water in the receptors. The difference between total score and vdW term correlations is largest for ICM and the two rDock methods. Glide-NA is the only method where both R_p_ and ρ_s_ are noticeably higher for the total score; for dry and wet receptors respectively, the R_p_ values are higher by 0.08 and 0.06, and ρ_s_ values are higher by 0.04 and 0.03 for the total score.

We then wanted to assess the affinity prediction for systems with waters in the binding pocket, excluding systems with ions in the original crystal structure (Fig. 1c). as these may be particularly difficult to model due to strong electrostatic interactions. We found that the highest R_p_ and ρ_s_ values are for Glide-NA with wet receptors (0.54 and 0.57). The next highest R_p_ and ρ_s_ respectively, is for Glide-NA (0.53) and AD6-scofu-1.0 (0.55), both with dry receptors. ICM with dry receptors has the lowest correlations (0.05 and -0.02). Unlike the full set, most methods have comparable or slightly higher correlations with wet receptors than with dry. The difference is largest for ICM (ΔR_p_ = 0.13 and Δρ_s_ = 0.14) followed by Vina (ΔR_p_ = 0.05 and Δρ_s_ = 0.05) and Glide-NA (Δρ_s_ = 0.05).

Lastly, we assessed the effect of retaining both waters and divalent cations from the crystal models when scoring (Fig. 1d). Because so many RNA ligand interactions are ion-mediated, we hypothesized that retaining them would improve performance. We found that Vina with wet receptors shows the highest R_p_ and ρ_s_ values (0.78 and 0.70), while Dock6 with wet receptors shows the lowest (0.23 and 0.23). Vina is the only method that shows higher values for both correlations with wet receptors. All other methods show a decrease in both correlations, except rDock, whose R_p_ increases slightly, while its ρ_s_ decreases. These decreases are larger than in the full set.

Our analysis thus far represents the best-case scenario for each scoring function. We have eliminated the step of docking and are looking only at how well the ground truth pose is scored. We next wanted to assess how the step of docking affects the performance of each program. We did this two ways, first by initiating docking with the crystal pose, and then by initiating with a randomly generated pose (Fig. 1e-f). For most methods, both correlations decrease from crystal to crystal-docked to random-docked poses. ICM is an exception where its correlations stay nearly constant with dry receptors and increase slightly with wet receptors. For random-docked poses, Vina with dry receptors has the highest R_p_ and ρ_s_ values (0.41 and 0.42), while AutoDock4 with wet receptors has the lowest (−0.01 and 0.10). Glide-NA with dry receptors, which had the highest values for the crystal poses, has R_p_ and ρ_s_ of 0.31 and 0.37, respectively. AutoDock4 with wet receptors also shows the largest drop between crystal and random-docked poses (ΔR_p_ = 0.39 and Δρ_s_ = 0.31), while Vina and ICM show the smallest change with both receptor types (≤ 0.09 for both correlations). The lower random-docked correlations coincide with the lower corresponding pose prediction success rate, discussed below. Like for crystal pose scores, correlations for docked poses are generally higher with dry receptors. ICM is the only method that is consistently higher with wet receptors, although rDock also has higher R_p_ with wet receptors for both docked poses.

### Assessment of how well docking programs predict binding pose

One of the common uses for molecular docking is to generate hypotheses for the binding pose of a drug molecule in the binding pocket. Redocking, which involves docking a ligand from a crystal structure back into its binding pocket, is commonly used to assess a method’s ability to accurately predict the experimental binding pose. Because this test does not require experimental binding energies, we could expand our dataset to include additional RNA-small molecule ligand complexes. To do this, we combined the dataset used to assess binding affinity prediction (Set 1) with additional structures from the HARIBOSS database that had a resolution of 3.5 Å or better, a molecular weight below 1500 kDa, and ligands that are not cofactors or additives (Set 2).

To test the dependency of the methods on the input ligand coordinates provided, we redocked ligands using two different starting poses: the crystal pose and a pose generated from SMILES (random). Additionally, docking was done with both dry and wet receptors to study the influence of crystallographic waters and ions on pose prediction. For each condition, the symmetry-corrected heavy atom RMSD of the best-scoring pose from the crystal pose was used to determine success. Three RMSD thresholds, 1.5Å, 2.0Å, and 2.5Å, were used to measure the success rates (SRs), defined as the fraction of successfully redocked structures in the set. The SRs corresponding to the 3 thresholds are called SR1.5, SR2.0, and SR2.5, respectively. RNA-ligand interaction fingerprints including nine contact types were also calculated for the crystal pose and all predicted poses. The fraction of crystal pose contacts retained in predicted poses was then evaluated.

In general, wet receptors showed higher success rates compared to dry for all docking conditions and methods (Fig. 2a, d). For the mean crystal docked SR2.0, the increase in success rates at 2.0 Å RMSD (SR2.0) is highest for Glide (10.7%) and ICM (12.9%) and lowest for rDock-solv (4.2%) and AD6-scofu-1.0 (4.9%) for Sets 1 and 2, respectively. ICM showed the highest increase in mean random-docked SR2.0 values for both Sets 1 (8.7%) and 2 (9.8%), while Glide-NA (1.3%) and AD6-scofu-1.0 (2.1%) showed the lowest for Sets 1 and 2, respectively.

**Figure 2.**
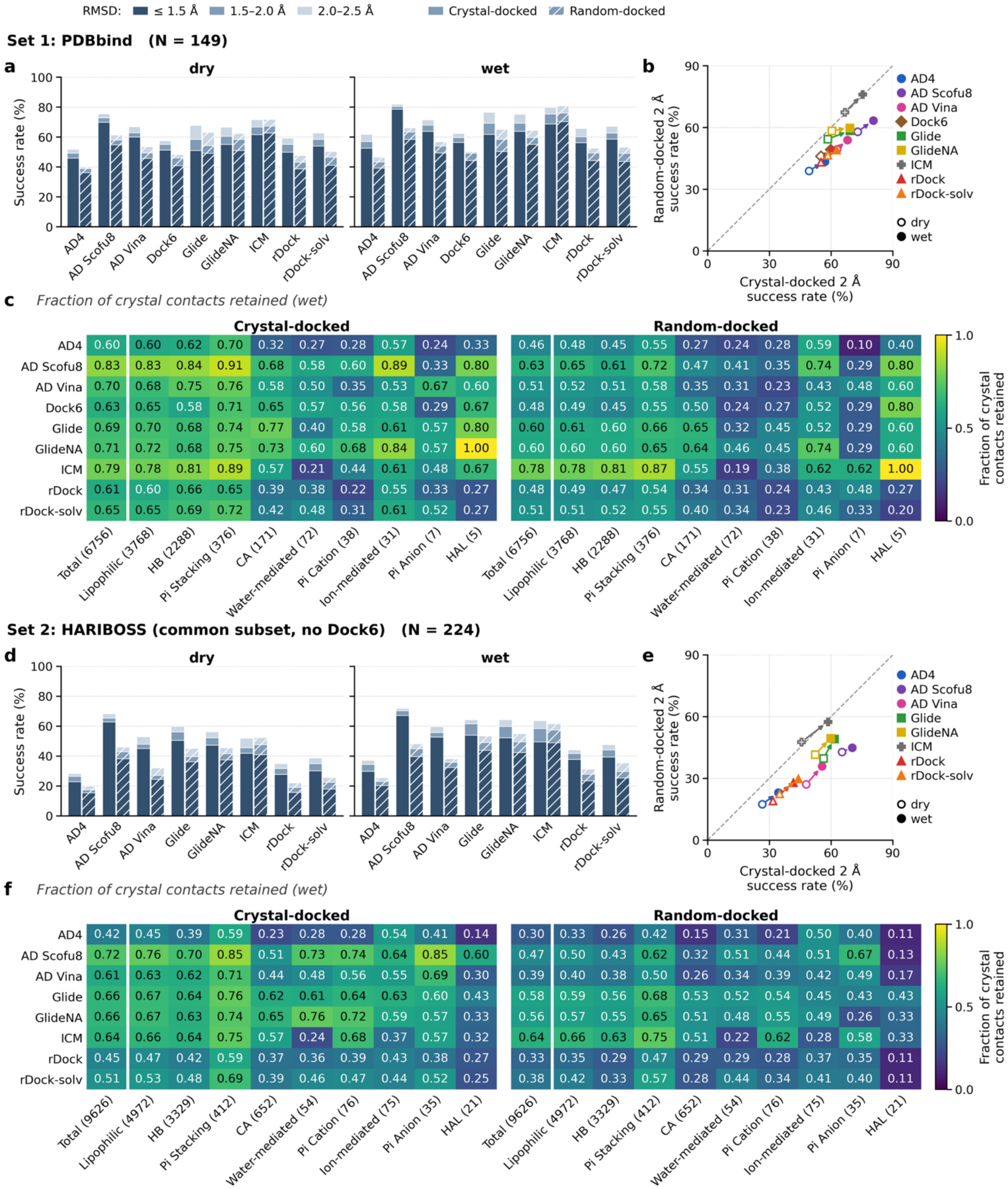
Pose prediction performance on Sets 1 and 2 and influence of ligand input pose and receptor condition on docking success. (a,d) Success rates at RMSD thresholds of 1.5, 2.0, and 2.5 Å for poses predicted starting from the crystal pose and a random pose with dry and wet receptors. (b,e) Success rates at 2.0 Å RMSD for poses predicted starting from the crystal pose and a random pose, with arrows pointing from dry to wet receptor conditions. (c,f) Fraction of crystal pose RNA-ligand contacts retained in predicted poses with wet receptors. The number of total contacts and 9 individual contact types from the fingeRNAt program are shown. For each column, the value in the parentheses gives the total crystal pose contacts in the set. All values are means (± standard deviation for c,f) across 3 repeats for all methods except Glide and Glide-NA.

All methods except ICM show higher success rates for crystal-docked than for random-docked poses (Fig. 2b, e). The difference in mean SR2.0 values between crystal-docked and random-docked poses was largest for AD6-scofu-1.0 (for Sets 1 and 2, 15.0% and 22.5%, respectively, for dry receptors, and 17.2% and 25.3%, respectively, for wet receptors). ICM is the only exception which shows higher random-docked SR2.0 values with both dry and wet receptors for Set 1 and with dry receptors for Set 2. The ICM SR2.0 is higher for crystal-docked poses by only 1.0% for Set 2 with wet receptors.

When looking at wet receptors docked starting with a random pose, the SR2.0 is highest for ICM (76.0% and 57.4% for Sets 1 and 2, respectively). AD6-scofu-1.0 or the two Glide methods are the next best. AutoDock4 has the lowest SR2.0 for both sets (43.4% and 23.0% for Sets 1 and 2, respectively). Dock6 and the two rDock methods are also among the least successful. Despite the similar SR2.0 values, the two Glide methods differ in the structures they successfully predict. For instance, among the wet, random-docked poses of Set 2, 110 structures were successfully predicted by Glide, of which 14 failed with Glide-NA; conversely, 111 were successful with Glide-NA, of which 15 failed with Glide. A similar comparison between rDock and rDock-solv could not be made due to the large difference in successfully docked ligands between the three docking runs for each method.

RMSD treats a pose as right or wrong, so we also asked how much of the experimental interaction pattern each predicted pose reproduces, scoring the fraction of crystal-pose contacts recovered for nine fingeRNAt contact types with wet receptors (Fig. 2c, f). For crystal-docked poses, total contact retention spans 0.60–0.83 in Set 1 and is highest for AD6-scofu-1.0 (0.83) and ICM (0.79) and lowest for AutoDock4 (0.60); retention is uniformly lower in the larger Set 2 (0.42–0.72), again led by AD6-scofu-1.0 (0.72), followed by Glide and Glide-NA (0.66 each). Even the best methods therefore discard roughly a fifth to a third of the native contacts. Starting from a random ligand pose lowers retention for every method, and the size of the loss mirrors the SR2.0 behavior: it is largest for AD6-scofu-1.0 (Δ 0.20 and 0.25 for Sets 1 and 2) and Vina (Δ 0.19 and 0.22), smallest for Glide and Glide-NA (Δ 0.08–0.11), and essentially absent for ICM (0.79→0.78 and 0.64→0.64), which makes ICM the highest-retaining method under random-pose input in both sets.

### Structural determinants of pose prediction successes and failures

Among docking runs which failed to find a <2 Å RMSD pose, failures may be categorized as either an error in search (where the crystal pose is scored better than the best pose found), or as involving potential scoring errors (where the best scored pose is >2 Å RMSD and is scored better than the crystal). This is visualized as positive (search failure) or negative (scoring failure) values in the y-axis of Figure 3 a-b. Over the redocking results on hydrated receptors, many docking software surveyed display balanced errors between these classes (Glide and Glide-NA rDock and rDock-solv, ICM, and AD6), while AutoDock4 and Vina show a greater fraction of failures involving scoring errors, identifiable by a negative value in the y-axis in Figure 3 a-b, which means that the docked pose scored better than the correct one. Interestingly, while most methods retain the same types of failures across docking of crystal-docked and random-docked ligand structures, the AD6 engine (used for AutoDock4, Vina and AD6-scofu-1.0 scoring functions) becomes dominated by search issues and Vina becomes more balanced between search and scoring, suggesting that for both of these methods different ligand structures can make search more complicated (Fig. 3a-b). For Dock6, many unsuccessful dockings lead us to exclude it from this analysis.

**Figure 3.**
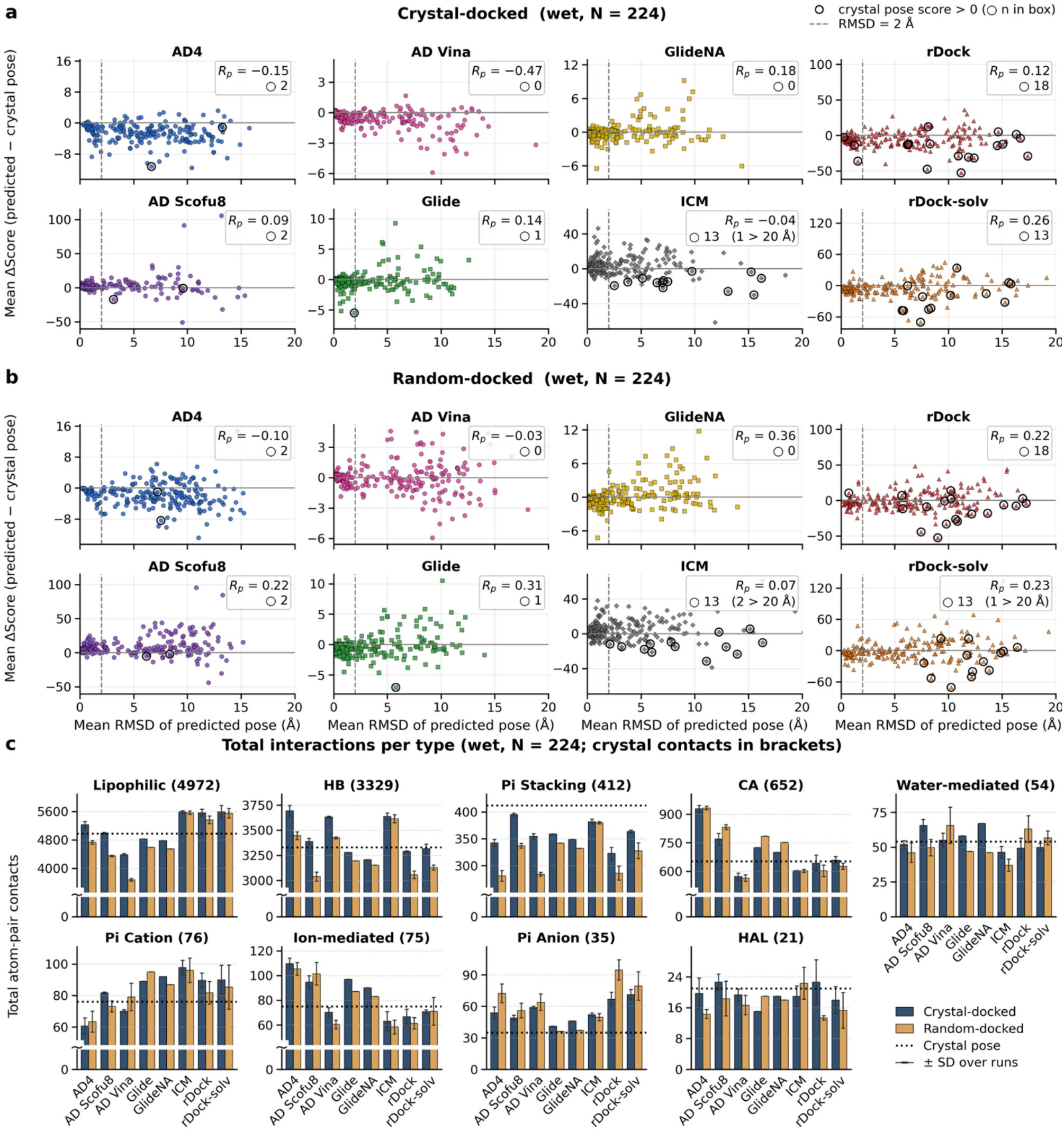
Sources of pose prediction failure and contact patterns across docking methods for Set 2. (a,b), Difference between the scores of the predicted and crystal poses with wet receptors plotted against the RMSD of the predicted poses. Poses were predicted starting from the crystal pose (a) and a random pose (b). Structures where the crystal pose score > 0 for a method are marked with a circle. (c), Number of total RNA-ligand contacts made by predicted poses with wet receptors for nine interaction types across all Set 2 structures. For each type, the value in the parentheses gives the total crystal pose contacts in the set. All values are means (± standard deviation for c) across 3 repeats for all methods except Glide and Glide-NA.

Interactions which are over or underrepresented in docking results relative to experimental structures may reveal scoring function issues. Across the board, all approaches tested showed errors in interactions with pi systems. Pi stacking was diminished relative to experimental observations, and pi-anion interactions were more prevalent (Fig. 3c). The only exception was cation-pi interactions, which were only undercounted by AutoDock4. These may reflect poor representations of the quadrupoles of these pi systems. Electrostatically driven interactions are also overrepresented in some methods: AutoDock4, AD6, Glide, and Glide-NA overestimated salt bridge formation and polar interactions mediated by ions, while ICM, rDock, rDock-solv, and Vina slightly underestimated these interactions on average. Hydrogen bonds, water mediated interactions, and lipophilic interactions had more balanced representation throughout this dataset, with the exception of Vina displaying fewer lipophilic interactions. AD6 shows worse hydrogen bonding when the input ligand has regenerated coordinates, possibly due to the search difficulties described above. All docking software gave comparable performance on halogen bond prediction, but the presence in the dataset is too low to be diagnostic of the quality of halogen bond representations (N=21).

### Assessment of hit identification from virtual screening

Virtual screening is common use of docking programs. The utility of a scoring function for a virtual screening task may be assessed by its ability to discriminate true binders from nonbinders. To benchmark different scoring functions accuracy in virtual screening, we curated four RNA targets that have been experimentally screened against libraries of small molecules. The targets we selected are the HIV-1 TAR hairpin, and three targets from the ROBIN database [29] with experimentally determined structures: thiamine pyrophosphate-specific riboswitch (TPP) (PDB ID 2GDI), <u>TE</u>lomeric <u>R</u>epeat-containing <u>R</u>N<u>A</u> (TERRA) (PDB ID 2M18), and <u>E</u>xpression and <u>N</u>uclear retention <u>E</u>lement (ENE-A9) (PDB ID 3P22). The TAR target has three sets of structures resolved: one peptide-bound crystal structure (PDBID: 9DE5), a ligand-bound NMR bundle (PDBID: 1ARJ), and a FARFAR-NMR ensemble (PDBID: 8THV), allowing us to examine the impact of input structure conformational diversity on virtual screening performance. For the NMR ensembles, the ligands were docked against all receptor states and the score evaluated was the lowest scoring pose across all structural states. The small molecule library for TAR was curated from an experimental screen of TAR and included 14 hits and 634 non-hits [24]. The ROBIN database comes from small molecule microarray screens in which one library of 24,572 compounds was screened against 36 nucleic acid targets, giving a binary hit or non-hit readout for each compound [29]. The authors of ROBIN did not determine target structures, so we selected RNA targets with independently determined atomistic structural models. The ligand library is the same for all three, but hits differ by target: 160 hits for TPP, 115 hits for TERRA, and 99 hits for ENE-A9.

Virtual screening performance varied across targets with no single scoring function performing the best overall (Fig. 4a-f). For the TAR structures Glide-NA, Vina, and ICM gave the strongest overall discrimination, each exceeding the molecular weight as a predictor on at least one of the three receptors (Fig. 4a-c). For TPP, only AutoDock4 and AD6-scofu-1.0 performed significantly better than molecular weight at discriminating active compounds from inactive compounds (Fig. 4d). For TERRA, six of the nine scoring functions performed better than random: Dock6 (AUC of 0.644), AD6-scofu-1.0 (AUC of 0.622), Glide (AUC of 0.606), ICM (AUC of 0.560), Glide-NA (AUC of 0.553) and AutoDock4 (BEDROC only) (Fig. 4e) and for ENE-A9 none of the scoring functions performed better than baseline (Fig. 4f). Notably, none of the scoring functions excelled in early enrichment highlighting a limitation in virtual screening against RNA targets. Of the four targets, only TERRA had scoring functions (Dock6, AD6-scofu-1.0, Glide, AutoDock4, Glide-NA) perform better than baseline on BEDROC.

**Figure 4.**
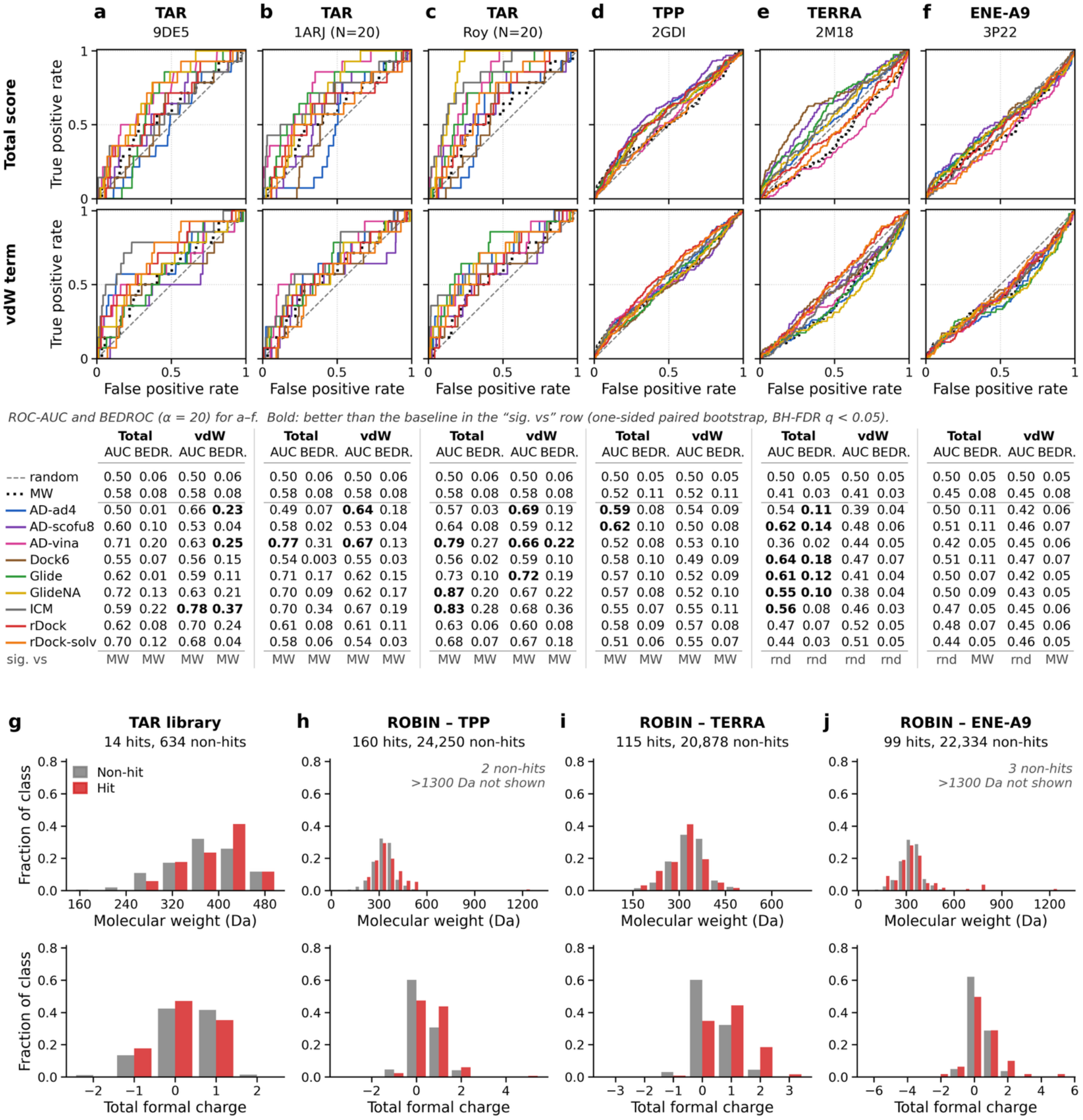
Virtual screening performance of docking methods on diverse RNA targets. (a-f), ROC curves for TAR (a-c), TPP riboswitch (d), TERRA (e), and ENE-A9 (f) using the total scores (top) and vdW term only (bottom). The TAR receptors are an X-ray structure (a), an NMR bundle (b), and an NMR ensemble (c), docked with the TAR library. The insets show the ROC-AUC and BEDROC20 values for each method and for the random and ligand molecular weight baselines. * and † mark enrichment values significantly better than the indicated baseline (pairwise bootstrapping test). (g-j), Distribution of molecular weight and total charge for hits and non-hits in the TAR library (g) and the ROBIN library for TPP (h), TERRA (i), and ENE-A9 (j), shown as the fraction of each class and counting all protonation states.

We also assessed the performance of just the vdW term of each scoring function in virtual screening (Fig. 4a-f) by taking only the vdW component of each docked pose’s energy. Given that the vdW term alone performed comparably to the full scoring functions in our scoring-function benchmarking, we wanted to assess whether it could also be effective for virtual screening. For the TAR structures the vdW term alone was competitive with the full score, and in several cases better (Fig. 4a-c). The largest change was for AutoDock4, whose mean AUC rose from 0.516 on the total score to 0.664 on the vdW term and whose mean BEDROC rose from 0.038 to 0.200, moving it from the weakest scoring function on TAR to one of the strongest. Using the vdW term alone, AutoDock4, Vina, ICM and Glide each performed significantly better than molecular weight on at least one TAR receptor. Across the ROBIN targets the opposite was found: none of the scoring functions performed significantly better than its baseline against any of the three targets. This suggests that for TAR a substantial part of the discriminating signal is carried by shape complementarity alone, whereas for the ROBIN targets the vdW term may carry less signal.

We also investigated whether ligand physicochemical properties influence scoring function performance (Fig. 4g–j), as scoring functions may exhibit biases toward particular ligand characteristics, such as molecular size or charge. For example, scoring functions may favor larger ligands due to their ability to form more interactions [31] or more charged ligands due to inadequate treatment of electrostatic and desolvation contributions [32]. The TAR hits tend to be larger than the non-hits, so molecular weight alone is a relatively strong predictor for this library, whereas for TERRA and ENE-A9 the hits have a smaller median molecular weight than the non-hits and molecular weight performs no better than chance. Scoring functions that favor larger ligands are therefore advantaged on TAR and disadvantaged on these targets. Vina illustrates this most clearly, ranking among the best functions on TAR but among the worst at TERRA and ENE-A9. The same trend is seen when only the vdW term is used, which improves discrimination on TAR but not across the ROBIN targets. This suggests that ligand size, like charge, contributes to the apparent performance differences between targets. Across all three ROBIN targets, hits tend to be more positively charged, especially for TERRA, whereas TAR hits tend to be more matched in charge to non-hits. Interestingly, TERRA, the target with the most difference in charge between hits and non-hits is also the target where the most scoring functions reach significance. This suggests that electrostatics may be playing a role in scoring function performance.

Across the three different TAR virtual screens, ensemble docking gave better performance on average with the Roy ensemble performing best of the three conditions and the 1ARJ ensemble performing slightly better than the crystal structure. Broadly, this suggests that accounting for RNA flexibility can improve virtual screening performance, but that the gain depends on how well the chosen ensemble samples the relevant conformations rather than on ensemble size alone.

Overall, there are target-dependent differences in scoring function performance and the optimal scoring function to use for a given screening task may be difficult to predict prospectively. Averaged across the six target conditions on total score, ICM gave the best early enrichment (mean BEDROC of 0.17), followed by Vina (0.15), Glide-NA (0.11), and Glide and AD6-scofu-1.0 (both 0.09). ICM also ranked first on the vdW term (0.19) and produced the single highest BEDROC value in the benchmark (0.37, against the 9DE5 structure), making it the most consistent performer across both score components. Even so, absolute enrichment remained modest throughout, and no scoring function performed well at more than a handful of the target conditions, indicating that considerable work remains to develop scoring functions that perform well for virtual screening against RNA targets.

## Discussion

In this study, we benchmarked various docking methods for pose prediction, affinity prediction, and active vs. decoy discrimination. The analysis that follows aims to identify the best programs for prospective applications. We measured performance using a variety of conditions related to ligand and receptor preparation, but two of those conditions are of particular relevance for interpreting our data. First, is the use of a random ligand conformer generated from SMILES, as opposed to using the experimental positions of the bound ligand as input to docking which are obviously unknown for prospective applications. Second, is the consideration of both wet and dry receptors. It is common for different ligands to induce different water arrangements in the binding site, therefore docking methods that perform well with both wet and dry receptors are more likely to succeed when the water’s positions cannot be accurately determined in advance.

For pose prediction, the best performing methods are, starting with the best performer, ICM, AD6-scofu-1.0, Glide-NA, Glide, and Vina. Notably, ICM is the only program that is independent of crystal vs. random pose, making it the most robust to ligand preparation. This is likely because either ICM minimizes all of the ligands degrees of freedom during or after docking, including covalent bond distances and angle bends, or because it regenerates the input ligand positions at the beginning of a docking using an internal method that may have better performance than the one we used to generate the random conformers (MolScrub [33]). While a comprehensive benchmark of ligand preparation methods is out of scope of this study, our data offers a few data points to quantify its impact on different metrics.

The resilience of ICM to input ligand conformer manifests not only for pose prediction but also for affinity prediction. In Fig 1e, most docking scores show decreasing correlation depending on the type of pose, with the highest correlations observed for using the experimental ligand pose directly, followed by a docked pose obtained by feeding the experimental ligand positions as input, and finally the worst performance is obtained with a docked pose from a random ligand conformer. However, ICM deviates from this norm and displays consistent correlation with binding affinity independently of which pose is used (it is the only program with a flat line in Fig 1e/f). Similarly, AD6-scofu-1.0 displays best pose prediction when using the input ligand positions for docking, but falls behind ICM if a random conformer is used instead, and this trend is observed also for affinity correlations: AD6-scofu-1.0 displays the best correlation with experimental ligand positions but shows a significant drop if a random conformer is used instead. This observation suggests that the dataset we curated to benchmark affinity prediction is sensitive to whether or not the true interactions between ligand and RNA are reflected by the docking scores.

The simultaneous pose and affinity prediction performance matter for virtual screening of molecule libraries, as docking scores are calculated from docked poses starting from random conformers. Thus, based on the results discussed so far, it is expected the methods that are simultaneously good for pose and affinity prediction to also be the best performers for hit identification. This is, in fact, true. Across the six targets tested, ICM displays the best average BEDROC (0.17), followed by Vina (0.15), Glide-NA (0.11), Glide and AD6-scofu-1.0 (both at 0.09). The remaining docking methods are at or below the BEDROC of molecular weight at 0.08. The same group is selected if we use AUC instead, although in a different order: Glide-NA (0.65), Glide (0.62), ICM (0.61), AD6-scofu-1.0 (0.60), and Vina (0.59). These are the same exact methods (5 out of 9) that display the best performance for pose prediction, and four of these five (Vina, ICM, Glide-NA, and AD6-scofu-1.0) are also the ones that display Pearson R > 0.2 with experimental binding affinities when using docked poses from random conformers for calculating docking scores.

Taken together, our data suggest a group of five methods with superior performance against RNA targets (ICM, Glide-NA, Glide, AD6-scofu-1.0, and Vina). The other methods fall behind (AutoDock4, rdock, rdock-solv, and Dock6). However, our interpretation can be challenged. First, the ICM correlation affinity drops significantly if one uses a rank order metric (Fig 1f) versus correlation (Fig 1e). However, we argue that small differences in binding affinity (within experimental error) can lead to large changes in the ranking, as many ligands have similar affinity values (thus Pearson R may be more robust than Spearman). Second, the binding affinity values used were taken from several different studies and measured using different techniques and experimental conditions, and the experimental uncertainty associated with the reported values was not considered for this analysis. Third, the screening metrics AUC and BEDROC rarely display statistical significance over molecular weight (MW) or a random prediction, weakening our conclusions regarding screening performance. Finally, using only the vdW component of each scoring function displays equally good correlation with binding affinities and similar screening performance. We speculate that electrostatics are not properly captured by the scoring functions, which is a difficult task with nucleic acids due to the charged nature of the backbone phosphate groups and the presence of mobile counter ions. This is a possible explanation for Vina doing well (it omits electrostatics) while Dock6, which is more grounded in physics and contains an electrostatic term, does less well. Despite these limitations, our data suffices to identify ICM, Glide-NA, Glide, Vina, and AD6-scofu-1.0 as the preferred methods for RNA docking.

## Methods

### Data Curation

Set 1:

From the PDBbind [30] v2025’s nucleic acid-ligand complex set (262 complexes), only RNA structures determined by X-ray and for which affinity data is in the form of Kd were retained. From the remaining 153, entries where the PDBbind K_d_ values did not match the original publication or could not be corroborated were dropped. In some cases, a set of multiple entries have only a single K_d_ value associated with them. The structures in these sets are typically of the same complex determined under different buffer conditions. In such cases, only the PDB with common ions like Mg^2+^, K^+^, Na^+^, etc was retained, since most of the corresponding K_d_ experiments were performed in the presence of these ions. The final set used for scoring and docking contains 143 structures. The temperature T at which K_d_ was measured was obtained from the original works and ΔG_binding_ was calculated using the expression RTlnK_d_, where R is the universal gas constant. In cases where the temperature information was not available, a standard value of 298.15K was assumed.

Set 2:

A list of all 608 X-ray or EM structures from the non-redundant HARIBOSS [9] set was downloaded in csv format (accessed March 2026). Structures with experimental resolutions greater than 3.5Å or where the molecular weight of the complex exceeds 1500kDa were removed. Of the remaining 391 structures, some contain only ligands that are artifactual or cofactors like spermine or glycols (ligand codes ‘SPM’, ‘SPE’, ‘SPK’, ‘EPE’, ‘PG4’, ‘1PE’, ‘MES’, ‘B3P’, ‘TAM’) and these were also removed. Some structures resolved to study RNA primer extension have binding modes where the ligand, typically a nucleotide or dinucleotide, base pairs with terminal RNA bases. These are not usually relevant to therapeutically targeting RNAs and such structures were also dropped. Of the remaining 335, 91 overlapped with Set 1 and were excluded, leaving 244 structures in Set 2.

TAR:

For virtual screening, the “optimized library” from (Ganser et al., 2018), which contains 14 hits and 637 non-hits was used to evaluate performance. Three different receptors were used for docking: an X-ray structure of TAR bound to the Tat protein’s RNA-binding domain (PDB 9DE5), an NMR bundle of TAR bound to arginine (PDB 1ARJ), and an NMR ensemble of unbound TAR conformations obtained by integrating Rosetta-FARFAR with NMR residual dipolar couplings and relaxation dispersion (PDBID 8THV).

ROBIN:

The ROBIN library was generated by screening 24,572 small molecules against 36 nucleic acid targets to identify hits. Three targets with distinct 3D structures and experimental structures available in the PDB were selected: TPP riboswitch (PDB 2GDI, 3-way junction), TERRA (PDB 2M18, G-quadruplex), and ENE-A9 (PDB 3P22, triple helix)

### Structure Preparation

All structures were prepared for docking using Schrödinger suite (release 2024-2). For the two pose prediction sets, each complex was fetched from the Protein Data Bank and unwanted hetero atoms belonging to cofactors or ions other than Mg2+ and Ca2+ were deleted for the wet receptors. The complexes were then prepared by running the ‘prepwizard’ utility, which performs addition of hydrogens, assignment of bond orders, and a restrained minimization. For dry receptors in Set 1, waters and all ions were also deleted prior to running ‘prepwizard’. Since Set 2 contains some large structures like ribosomes, for convenience, the dry receptors were obtained by deleting waters and ions from wet receptors and no separate ‘prepwizard’ step was performed.

The prepared structures were visually inspected to ensure proper processing. Incorrectly assigned bond orders or protonation states, and missed hydrogen bonds between ligand and RNA were manually corrected. The ligand and RNA receptor, the latter including waters and ions if present, were then saved separately as sdf and pdb files, respectively.

For the TAR binders ranking and four virtual screening studies, all receptors were prepared with the same methods as the dry Set 1 receptors. All ligand libraries were prepared using LigPrep at pH 7.4±0.2. The files prepared in Maestro were then processed as required for individual docking programs. For pose prediction experiments, random ligand conformers were generated with MolScrub [33].

### Docking Protocols

The crystal ligand was used as the reference to define the docking box for all holo receptors. In Part 3, for TERRA (PDB 2M18) and ENE-A9 (PDB 3P22) which are apo structures, centrally located nucleotides, G17 and U11, respectively, were used instead. For TAR structures without a bound ligand, the following procedure was used: the 1st structure in the 1ARJ TAR NMR bundle was aligned in PyMol to each receptor and then the 1ARJ ligand was saved as an sdf file to be used as the reference. For redocking, the box dimensions and exhaustiveness of docking were kept as default values wherever applicable. The box size was increased to include a larger region of the receptor for the ranking and virtual screening studies. This ensures that the apical loop is included for TAR and ENE-A9, and the entire G-quadruplex is included for TERRA. To account for the larger search space, exhaustiveness was also increased. All redocking runs were repeated with 3 random seeds for all programs except Glide which does not use a random seed.

#### Docking with the AutoDock Suite

Docking and rescoring with the Vina, AutoDock4, andAD6-scofu-1.0 scoring functions was performed in the AutoDock6 engine (unpublished). All receptor, ligand, and cofactor parameters were assigned using the Meeko software package [34]. Residues or cofactors more than 10 Ångstrom from the ligand that did not have default parameters in Meeko were deleted. For pose prediction, scoring, and rescoring experiments default search parameters were used. For virtual screening experiments AD_heuristics_prefactor was set to 2.0 and chain_threshold was set to 0.8 to make the search more exhaustive.

#### Dock (v6.12)

UCSF ChimeraX 1.10.1 [35] and Dock6’s auxiliary programs were used to process the receptor and ligand files. Partial atomic charges were assigned to both using the addcharge command in ChimeraX and were saved in mol2 format. Additionally, the receptor was saved without hydrogens in .pdb format, which is used by the DMS program (https://www.cgl.ucsf.edu/Overview/software.html#dms accessed April 2026) to generate the molecular surface of the receptor. The spheres used to orient docked ligands were generated with the sphgen program [36] using this molecular surface file. Spheres within 10Å of the ligand were selected and a box with a 5Å padding around these spheres was created. The grid maps were calculated within this box. For virtual screening, spheres within 15Å of the reference ligand were selected instead of 10Å.

The scoring runs were performed by setting the conformer_search_type to ‘rigid’, and orient_ligand and minimize_ligand set to ‘no’. Those complexes for which these failed due to the ligand conformation not lying completely within the grid box were processed again; the box padding was increased to 10Å and the grids were recalculated. Redocking was performed using the ‘flex’ conformer_search_type and all default parameters. For the ranking and virtual screening studies, the max_orientations parameter was increased from its default value of 1000 to 2000.

#### Glide (2025-3)

The receptor and reference ligand were saved into a common mae file. The inner and outer docking boxes with default dimensions were defined around the ligand and the grids were calculated by running the ‘generate_glide_grids’ command on this mae file. For blind docking, a 25Å inner box and 30Å outer box were used.

The scoring run was performed by setting DOCKING_METHOD to inplace and to confgen for the pose prediction runs. The CANONICALIZE option, which discards the input ligand coordinates, was set to False and True for the crystal-docked and random-docked runs, respectively. The CV_CUTOFF value was increased to 500 to ensure that an output pose/score is generated for all runs. The nucleic acid scoring function was used by setting NUCLEIC_ACID_MODE to True. All runs were performed using both the default and the nucleic acid scoring functions.

#### ICM (v3.9.4)

The receptor and the reference ligand were read into a complex which was converted to an ICM object using the convertObject macro. The scoring run was done by running the scanScoreExternal command on this ICM object. Redocking was performed using the dockBatch script, which automates calculation of grid maps and docking with ‘effort’ = 3. For the blind docking runs, the binding pocket was defined as all receptor atoms within 20Å of the reference ligand. The grid maps were then calculated for this region using the dock5CalcMaps macro. The dockScan script with ‘effort’ set to 6 was then used for docking.

#### rDock (v24.02.192)

Receptor pdb files were converted to mol2 format using PyMol. In the case of wet receptors, water molecules were extracted in PyMol and saved into a solvent-only pdb file as required and the rest of the receptor was saved as a separate mol2 file. The cavity mapping and docking site preparation step was performed by running rbcavity using the reference ligand method. For blind docking, the radius of cavity mapping region was increased from the default value of 10Å to 20Å. The scoring run was performed using the score.prm and score_solv.prm protocols and pose prediction runs using the dock.prm and dock_solv.prm protocols. 50 docking runs per ligand were used for redocking and 100 for blind docking. Water molecules in wet receptors were kept fixed in place for all runs.

### Correlative analysis

The Pearson’s correlation coefficient (R_p_) and the Spearman’s rank correlation coefficient (ρ_s_) were used to measure the correlation between docking score and ΔG_binding_. These metrics were calculated for the total score and the vdW component for the crystal and docked poses with both dry and wet receptors. ICM and AD Vina do not have an explicit vdW term, so the ‘dEgrid’ and the ‘gauss1’, ‘gauss2’, and ‘repulsion terms’, respectively were used. For structures with multiple ligand copies, the scores were averaged. The correlations were also calculated for two subsets: (i) the ‘water’ subset (N=68) which includes only structures where at least 1 water molecule and no ions are within 5 Å of the ligand and (ii) the ‘ions’ subset (N=31) which includes only structures where at least 1 ion lies within 5 Å of the ligand, regardless of water molecules. These subsets were identified by running a PyMol script on the prepared wet structures. For the methods which included 3 docking runs, the metrics were calculated independently for each run and the mean and standard deviation was reported.

### RMSD calculation for pose predictions

The symmetry-corrected heavy atom root mean square deviation (RMSD) between the best-scoring docked pose and the crystal pose was calculated using spyrmsd. Success rates, defined as the fraction of docked ligands with RMSD ≤ 1.5, ≤ 2.0, and ≤ 2.5 Å, were then calculated for both Sets 1 and 2. For the methods which included 3 docking runs, the success rates were calculated independently for each run and the mean value was reported.

### Interaction fingerprinting

Before running fingeRNAt [21], the docked output files from the various programs were standardized. The Dock6 mol2 outputs and AutoDock pdbqt outputs were first converted to sdf format using OpenBabel and Meeko, respectively. The output ligand poses from the rDock methods, when docking wet receptors, include water molecules. These were removed prior to processing. All other programs produce either sd or sdf outputs without water molecules.

The docked pose for each ligand was reassigned bond orders and formal charges using the corresponding crystal ligand sdf as a reference template. The docked pose and template were first reduced to heavy-atom connectivity graphs which were mapped onto each other with RDKit (v2025.03.5)’s GetSubstructMatch function. The template’s bond orders and formal charges were then copied to the docked pose, and it was saved as sdf. Hydrogens and all atomic coordinates were left unchanged from the original output files.

The fingeRNAt program was run using the receptor pdb and ligand sdf files to calculate nine contact-types made by the crystal and docked poses with the receptor. The ‘detail’ mode was used to capture information such as the ligand and receptor atoms involved in each calculated interaction.

### Enrichment, paired bootstrapping

The overall and early enrichment ability of various docking methods was evaluated using the area under the receiver operating characteristic curve (AUROC) and Boltzmann-Enhanced Discrimination of Receiver Operating Characteristic (BEDROC) [37], respectively. BEDROC was calculated for α=20. The standard baseline for ROC-AUC is 0.5, corresponding to random ranking. For BEDROC, it is the expected value when hits are uniformly distributed across the ranked library. However, scoring functions used for docking often score larger ligands more favorably than smaller ones [38]. To account for this, we used a molecular weight baseline for targets where the hits may show a size bias. This baseline enrichment was calculated by ranking ligands by molecular weights instead of docking scores for both metrics. For each metric and each target, the MW or standard baseline value was selected depending on whichever is higher.

To test if any method offers a significant improvement over the baseline, we use a stratified paired bootstrapping scheme (n=10,000): each replicate contains the same number of hits and non-hits as the original library and was constructed by sampling with replacement. The ΔROC-AUC and ΔBEDROC between the docking method and the baseline was calculated for all replicates. The 1-sided p-value was taken as the fraction of replicates with Δ ≤ 0. The Benjamini-Hochberg (BH) correction for multiple testing was applied to control the false discovery rate. The BH procedure was used to convert the p-values to q-values and an improvement a difference was considered significant if q < 0.05.

The extent of agreement between different methods was evaluated pairwise using the Jaccard index. It is defined as the ratio of the number of hits identified by both methods to that identified by either, within the top 10% of ranked ligands.

## Data Availability Statement

All datasets for this study are available at https://doi.org/10.5281/zenodo.25082217

## Acknowledgments

We thank Kebin “Tina” Cheng for her assistance with data generation and preliminary analyses during the early stages of this project. Authors MH and AB contributed equally and share second authorship; either may list their name in the second position on their CV. This work was supported by startup funds from Scripps Research to MK, the Center for Structural Biology of HIV RNA (U54 AI170660) to MK, the NIH Director’s Early Independence Award (DP5OD037420) to MK, and the National Institutes of Health grant R01GM069832 to SF. Additional computational resources were provided by the high-performance computing facilities at Scripps Research.

